# Immunogenicity and Protective Efficacy of Three Antigen Doses of an Inactivated Avian H9N2 Influenza Vaccine in Chickens

**DOI:** 10.64898/2026.12.17.775000

**Authors:** Abdul Rauf, Heejeong Seo, Sang Heui Seo

## Abstract

H9N2 low-pathogenic avian influenza virus (AIV) is endemic in global poultry, zoonotic and donates internal genes to H5Nx and H7N9 viruses. It has evolved since 2001 in Korean poultry and re-emerged in 2020 despite vaccination programs. This study tested the immunogenicity and homologous protective efficacy of a formalin-inactivated oil-emulsion vaccine prepared from H9N2 (A/Chicken/Korea/S1/2024) AIV at three antigen doses. The egg-propagated virus was inactivated with 0.02% formalin at 4°C. It was formulated with Montanide ISA 70 VG (30:70 antigen:adjuvant) at 100, 200 or 400 hemagglutination (HA) units per dose and was inoculated in three-week-old SPF chickens. Serum HAI titers were measured on days 10, 20 and 30 post-vaccinations and geometric mean titers (GMTs) were evaluated. On day 30, vaccinated birds and unvaccinated controls were challenged intranasally with homologous virus. All doses induced measurable HAI antibodies. GMTs rose from 1:113–1:211 on day 10 and were 1:269–1:780 on day 30 and did not differ significantly among doses at any sampling day. Viral shedding was detected in challenge control birds and histopathological lesions were also seen in lungs. No virus was detected in pooled tracheal, cloacal or lung samples from any vaccinated group. A single dose (even 100HA units) of the inactivated H9N2 (A/Chicken/Korea/S1/2024) AIV vaccine induced antibody titers and induced protection. These findings support this isolate as a candidate seed strain for updated H9N2 vaccines in Korea and suggest that lower dose can be useful for vast level vaccine production.

## 1. Introduction

H9N2 avian influenza virus (AIV) is considered to be originated from gulls and shorebirds [1]. In the current scenario, it is predominantly pathogen of poultry and it was first isolated in 1966 from turkey flocks in US [2]. It is present worldwide in the form of two primary lineages i.e., the American lineage which is dominant in wild birds and the Eurasian lineage which is dominant in poultry and has further sub lineages i.e., G1, Y280 and Korean Y439 [3, 4]. Beyond the animal health, H9N2 has also zoonotic significance that has been reported since 1999 and its serological positivity rate is reported about 10-37% in humans which necessitates its control and eradication [5–7]. Sequenced zoonotic isolates are reported to belong to G1 and Y280 lineages and both of the lineages are notorious as genetic donors to H5Nx and H7N9 AIVs which are potential and lethal zoonotic strains [8–10].

In Korea, first outbreak of H9N2 in poultry was reported in 1996 [11]. Since 2000, it is considered as endemic, particularly in layer farms [12]. Since 2007, use of inactivated vaccines against H9N2 has been permitted and it reduced the outbreak events in Korea [13]. Despite the implementation of vaccination programs, the virus was detectable in live birds’ markets [14]. Lee and Song [3] reported the evading evolution of H9N2 in Korea. However, intensive control measures during the pandemic of H5Nx in 2017/2018 further reduced the detection of H9N2 in live bird markets [14]. With a gap of two years, re-emergence of H9N2 was seen in 2020 because the virus had certainly undergone antigenic changes [14].

Inactivated vaccines are thought to be the most important tool to combat H9N2 AIV in poultry flocks [15]. In fact, inactivated vaccines are the only recommended sort of vaccines while talking about regulatory approval and expecting risk free vaccination by reversion mechanism [16]. Hence, recent studies from Pakistan, Iran, UAE, Morocco, China, Austria, Egypt and Korea have also evaluated the efficacies of inactivated oil emulsion vaccines using different isolates and used them against H9N2 AIV [15, 17–26]. Previously, use of inactivated vaccines has also been expanded to turkeys, ducks, geese and zoo birds [16, 17, 27, 28]. Not limited to H9N2, inactivated vaccines have been developed and trialed against H7N2, H5N1, H5N8 [29–32]. However, when the virus undergoes antigenic shift or antigenic drift, it is important to update the vaccine seed virus and match with the field strain [15, 24]. Otherwise, there is a risk of reduced protection and more replication that leads to alarming mortality in birds, quick evolution of virus, adaptation to mammalian hosts and enhanced virulence [15, 33–35]. Particularly in Korean context, different studies have prepared and evaluated inactivated vaccines against H9N2 isolates including (A/chicken/Korea/Q30/2004), (A/chicken/Korea/ADL0401), (A/Korea native chicken/Korea/LBM314/2020), (A/Korean native chicken/Korea/LBM564/2017) and (A/chicken/Korea/01310/2001) [18, 24, 36, 37]. To the best of our knowledge, there is no poultry vaccine efficacy assessment in Korea and comparison with new antigenic isolates of H9N2 AIV, especially after 2020. Additionally, antigen dose during vaccine preparation has a significant impact on vaccine’s overall immune response [38]. Therefore, WOAH [16] recommends the vaccine trials with three diluted doses followed by viral challenge which is a strategy used in this study. This study not only evaluates a formalin based inactivated vaccine but also compares three concentrations of viral particles for optimum immune response in poultry birds from a recent isolate of H9N2 (A/Chicken/Korea/S1/2024) AIV.

## 2. Materials and methods

### 2.1. Virus and animals

H9N2 (A/Chicken/Korea/S1/2024) AIV was previously isolated from chicken on the field and grown in fertilized Specific Pathogen Free (SPF) eggs (White Leghorn). Eggs were incubated for 9 days and then inoculated with 0.1ml of the virus. Virus was permitted to propagate for 48 hours and was refrigerated at 4 for 24 hours before fluid collection according to the guidelines provided by World Organization for Animal Health [16]. Turkey fresh RBCs were washed three times with PBS before performing hemagglutination (HA) and hemagglutination inhibition assays (HAI) during the study. Hemagglutination assay (HA) was performed with 50µl of 0.5% turkey fresh RBCs and 50µl of allantoic fluid to assess the viral agglutination capacity. Fluid was then collected from positive eggs and centrifuged four times to remove cellular debris using centrifugal filter units (Millipore, Germany) at 3000 RPM for 30 minutes at 4 (overall, 2hrs). Then, HA assay was performed using 25µl PBS, 25µl collected virus (serially diluted) and 50µl of turkey fresh RBCs (0.5%). Finally, H9N2 (A/Chicken/Korea/S1/2024) AIV having HA titers 2^9^ (512HA) was obtained and stored at - 70 . All the experiments were approved by animal ethics committee of the institute and conducted in BSL 2 facilities at dedicated animal research center facility at Chungnam National University (202510A-CNU-233). Experimental birds were provided ad libitum feed and water during trials.

### 2.2. Virus inactivation and vaccine preparation

Inactivation of virus was achieved using the similar procedure as stated previously [37, 39]. Briefly, the collected virus was inactivated using 0.02% formalin and incubated for 24 hours at 4 . Viral inactivation was assessed through three back passages inoculating (0.1ml) in SPF fertilized eggs on day 9, allowing it to propagate for 48-72 hours, keeping it at 4 overnight and performing HA with 0.5% turkey fresh RBCs. The inactivated virus and adjuvant Montanide ISA 70 (Montanide ISA 70 VG, SEPPIC Co., Puteaux, France) were mixed in a percentage of 30% and 70% respectively as also previously used [18, 21, 24]. Antigen-adjuvant were mixed robustly first by slow and continuous pipetting, and then vortexed. The resultant was administered on the same day. Additionally, three vaccine antigen doses i.e., 100HA, 200HA and 400HA were prepared to be trialed. Dose corresponding viral volume was mixed with PBS to maintain ratios of viral antigen and adjuvant i.e., 500ml vaccine volume was prepared with 150ml of antigen and 350ml of PBS. 2.5µl of inactivated virus and 147.5µl of PBS, 4.9µl of inactivated virus and 145.1µl of PBS and 9.8µl of inactivated virus and 140.2µl of PBS was used for preparing 100HA, 200HA and 400HA doses respectively. Lower antigen doses require less virus for vast vaccine volume productions.

### 2.3. Vaccine trials in birds and antibody titer assessment

SPF fertilized eggs were hatched and reared in the dedicated facility at animal research center. Birds of three weeks of age (n=5 for 100HA, n=8 for 200HA, and n=5 for 400HA) were vaccinated with 0.5cc/bird intramuscularly and housed in separate cages. Since this study is preliminary to establish the inactivated vaccine protocol specifically for H9N2 (A/Chicken/Korea/S1/2024) AIV, small number of birds were recruited rather than many birds or flock level involvement. Control groups birds were taken as n=6. Sera were collected on days 10, 20 and 30 post vaccination and stored at -20 . Antibody titers were measured by performing hemagglutination inhibition assay (HIA) using 0.5% turkey fresh RBCs. Briefly, serum was heat inactivated at 56 for 30 minutes prior to HAI. 45µl of PBS was added in first row of 96 well microtiter plate and 25µl was added in remaining well. 5µl (1:10 dilution) of each serum was added in first well and serially diluted (25µl) until the last well. 25µl of H9N2 (A/Chicken/Korea/S1/2024) AIV having HA titers 2^3^ (8HA) was added in each well and allowed to bind to seral antibodies for 15 minutes. A volume of 50µl of 0.5% turkey fresh RBCs was added in each well and allowed to bind to free viral particles for 30 minutes. HAI titers were converted as (log2 values×10) for each serum.

### 2.4. Vaccine protection assessment

All vaccinated and control groups were challenged intranasally (500µl each side) after 30 days of vaccination with homologous H9N2 (A/Chicken/Korea/S1/2024) AIV having 2^7^ HA units and 6log_10_EID_50_/ml. Similar EID challenge was also given in previous studies [16, 18, 20, 24, 40]. Lung tissues were taken on 6^th^ day post-challenge and homogenized as 0.5g tissue in 0.5ml PBS with a speed of 6.5M/S, 3 cycles and for 2 minutes using tissue homogenizer (BeadBlaster™ 24 Microtube homogenizer with 24 x 2.0 mL tube holder). Cloacal and tracheal swabs were collected on days 3, 6, 9, and 14 post challenge from all the birds in Eppendorf tubes containing 0.3ml (tracheal) and 1ml (cloacal) of 2X antibiotic solution containing streptomycin sulfate and penicillin G sodium salt (gibco, Life Technologies Corp.) and stored at -70 . Swabs collected from birds within each group were pooled according to sampling day and sample type (tracheal, cloacal or lung tissue). The strategy was to first assess the pooled samples and then proceed for individual sampling and comparison if shedding was detected. The pooled samples were titrated serially in triplicate embryonated SPF egg series to achieve the protection evaluation precision as similarly done by Park et al. [24]. Before inoculation into fertilized eggs, all the stored samples were well vortexed and filtered using 0.20µm cellulose acetate syringe filters (Syringe Filter (CA), HYUNDAI MICRO, Korea). For vaccinated groups, SPF fertilized eggs on 9^th^ day of incubation were inoculated with 0.1ml of tracheal, cloacal and homogenized lung tissue fluids up to 10^−6^ dilutions and for control groups, dilutions were made up to 10^−5^. Dilutions were made with PBS containing antibiotics. Inoculated eggs were further incubated for 72 hours and kept at 4 overnight before HA assay. EID_50/_ml values of challenge control group were calculated using Reed-Muench method.

### 2.5. Histopathology of Lungs

Lungs were taken on 6^th^ day post challenge, stored in 10% formalin and rinsed in water for 4 hours before processing. Lung tissues were cut and medial to central sections were selected for histopathological examination. Tissues were processed and embedded in paraffin manually using the procedure as described [41, 42, 43].

5µm sections were cut using microtome, dewrinkled in hot water (45) and dried at 37 overnight. Hematoxylin and eosin staining was performed and slides were dried for two hours before microscopic examination. Microscopy was performed and tissues were snapped using Olympus DP70 microscope (Olympus Corporation, Tokyo, Japan). Images were visualized in QuPath (v 0.7.0) and enhanced using ImageJ extension of QuPath [44].

### 2.6. Statistical Analysis

HI titers were log2-transformed as log2(titer/10). GMTs and standard errors were calculated on the log2 scale and back-transformed. Differences in titers among the 100HA, 200HA and 400HA groups were evaluated separately at each sampling day using the Kruskal–Wallis test. *Rstatix, tidyr, and ggplot2* packages were used in R for analysis and graph plotting.

## 3. Results

### 3.1. Antibody Titer Assessment

GMTs of antibodies were measured using the HAI assay from sera on day 10, 20 and 30 post-vaccinations for all of the vaccinated groups i.e., 100HA, 200HA and 400HA. Highest GMTs were recorded on day 20 by 400HA vaccine dose group i.e., 1:905. On day 10, 100HA dose group and 400HA groups showed identical GMTs i.e., 1:113. On day 30, 200HA vaccine group showed maximum mean titers i.e., 1:780. Detailed pattern of GMTs along with standard errors is given in figure 1. Lowest and highest GMTs observed on any of the selected days were 1:113 and 1:905 respectively. However, GMTs did not differ significantly among the three doses groups at any sampling day (p > 0.05) and the p values remained 0.54, 0.24, and 0.36 for day 10, 20 and 30 with respectively.

**Figure 1.**
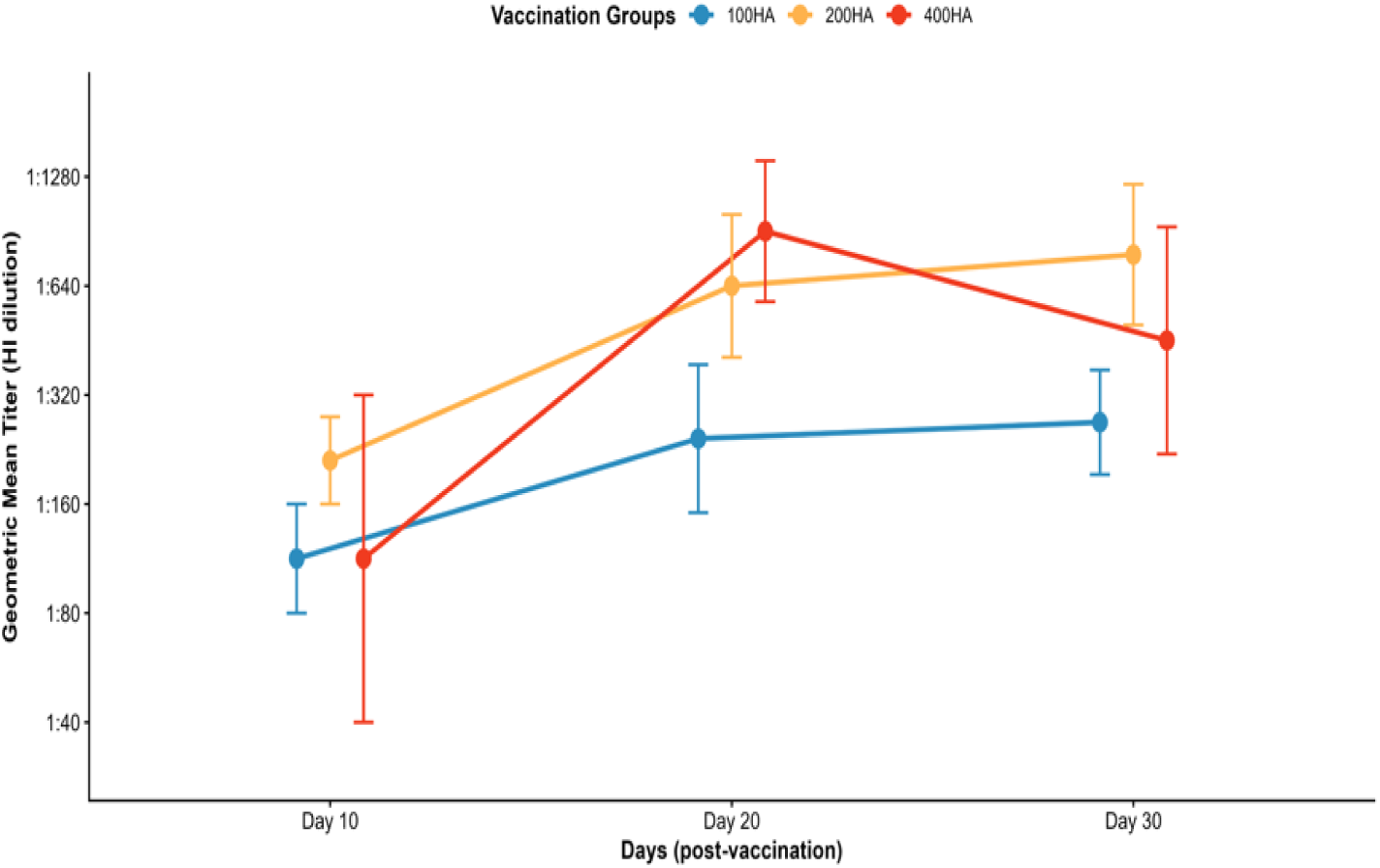
Seram HAT antibody titer kinetics observed in SPF chickens with 100HA, 200HA and 400HA antigen loads of formalin-based oil emulsion inactivated vaccine. Sera were collected on days 10,20 ad 30 post-vaccinations. Data points represent geometric mean titers of specific antigen doses i.e., 100HA (blue), 200HA (yellow) and 400HA (red) plotted on 2 log_2_, binary dilution scale and error bars indicate the ±1 standard error of mean. 200HA, 400HA and again 200HA peaked on day 10, 20 and 30 respectively.

### 3.2. Viral shedding and protection

No virus isolation or shedding was detected from tracheal and cloacal swabs of all the vaccinated groups on all the selected days post-challenge i.e., 3, 6, 9 and 14. Samples from vaccinated and challenge control birds were inoculated up to 6 dilutions i.e., 10^−6^ and 10^−5^ respectively. In contrast, both tracheal and cloacal swabs from challenge control group showed viral propagation when challenged with homologous H9N2 (A/Chicken/Korea/S1/2024) AIV and was detected using HA assay. Details of pattern of virus replication in challenge control group and complete absence in vaccinated groups is shown in figure 2. Calculated values for EID_50_/ml are shown in figure 2 using Reed-Muench method. None of birds were found dead and no clinical signs were observed in vaccinated group during the 14 days of observation which is a common feature of LPAI studies [16, 18, 20, 38]. However, nasal and ocular secretions were seen in birds of challenge control group.

**Figure 2.**
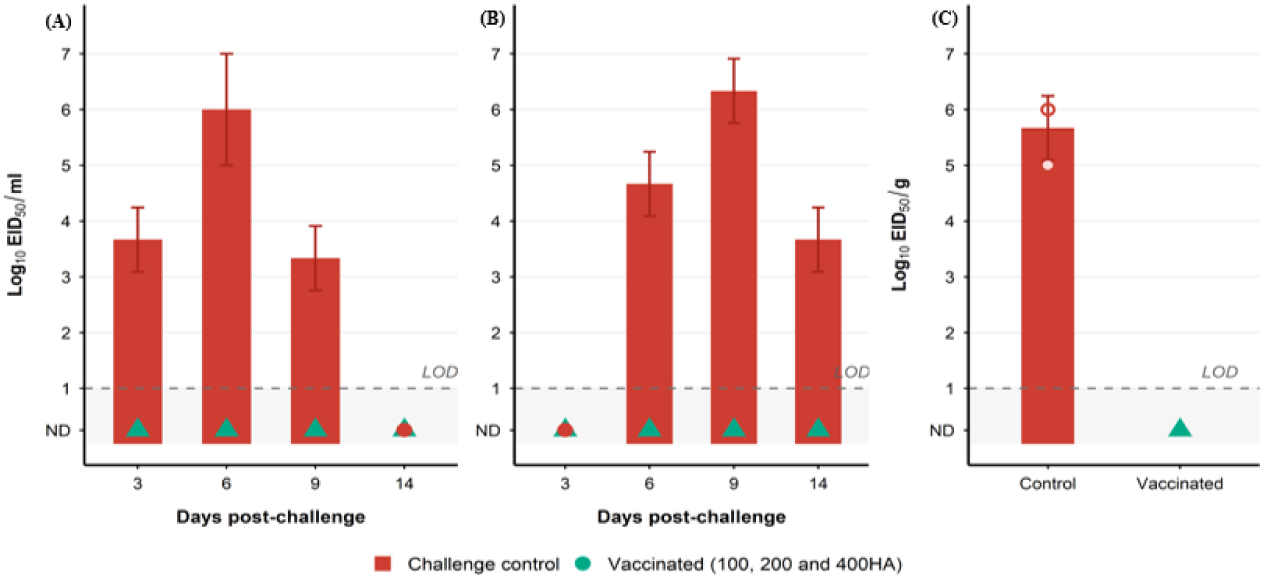
Viral shedding and lung viral load in vaccinated and challenge-control chickens after homologous H9N2 avian influenza virus challenge. Tracheal (A) and cloacal (B) swabs were collected on days 3,6, 9 and 14 post-challenge, and lung tissue (C) was collected on day 6 post-challenge. Swabs from birds within each group were pooled and titrated in triplicate in embryonated SPF chicken eggs. Bars Show the mean log_10_ EID_50_/ml (swabs) or log_10_ EID_50_/g (lung) of the challenge-control group, and error bars show the standard deviation among technical egg-titration replicates. In panel C, open circles show the three individual replicate values. Virus was not detected (ND) in any pooled tracheal, cloacal or lung sample from the 100HA, 200HA or 400HA vaccinated groups, shown as triangles at ND. The shaded area below the dashed line marks values under the assay limit of detection (<10^1^ EID_50_/ml or g).

### 3.3. Histopathological Examination of Lungs

Two images from each group were compared for better understanding and evidence of tissue protection. Overall, fully intact tissue was observed in control group including visible parabronchial space, exchange tissue, air capillaries, parabronchial arteries, arterial tissues, blood vessels and inter bronchial septum. Reliable intact tissue and structures were observed in all vaccinated groups i.e., 100HA, 200HA and 400HA including exchange tissue, blood vessels, air capillaries, intrabronchial septum, intrabronchial arteries and arterial muscles. Severe congestion and degradation of tissue structures was observed in challenged control group including degradation of exchange tissue, parabronchial arteries, and air capillaries. However, mild cellular infiltrations and mild congestion were observed in 100HA group as indicated in figure 3.

**Figure 3.**
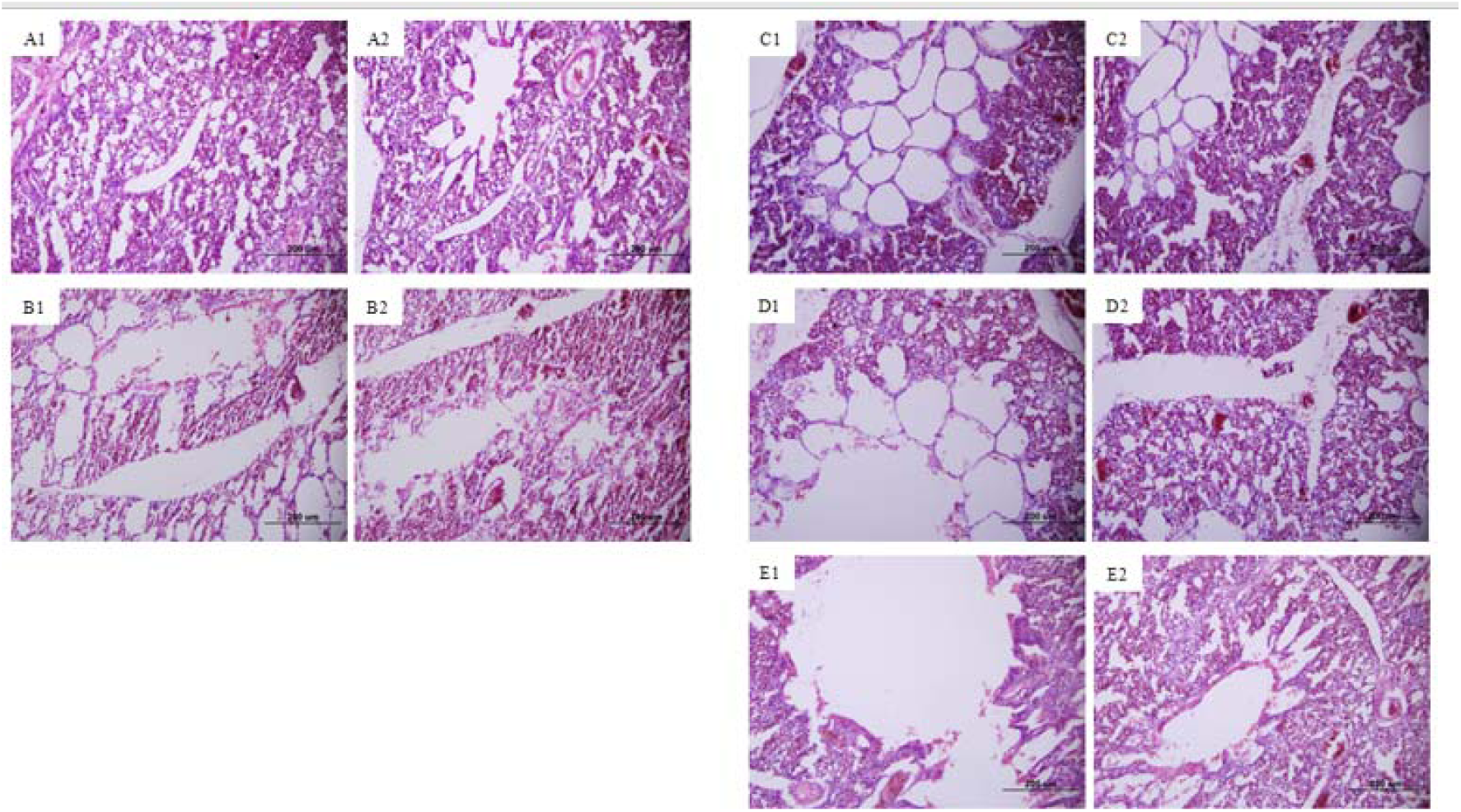
Histopathological examination of control (A1, A2), challenge control (B1, B2) and vaccinated groups i.e., 100HA (C1, C2), 200HA (D1, D2) and 400HA (E1, E2). Clear structures are evident in the control and vaccinated groups including parabronchial space, blood vessels, exchange tissue including infundibula, air capillaries, intrabronchial septum, arterial muscles. Comparatively, non-consistent tissue structures are present in challenged control group, especially parabronchial arteries and exchange tissue and cellular infiltrations are seen in 100HA vaccinated groups. Cellular infiltrations, congestion and degraded tissue structures are denoted by black arrows, black arrow heads and blue arrow heads respectively.

## 4. Discussion

H9N2 AIV is endemic in poultry in Europe, Africa, Asia and America though its different lineages are more region specific [8]. Not limited to birds, H9N2 AIV is considered important in contributing its genes to potential zoonotic human AIVs [9]. Therefore, effective control of H9N2 AIV is necessary to reduce its economic and medical consequences. Strain or isolate specific vaccines are required for optimum safety of poultry flocks, especially to reduce viral shedding which directly impacts the antigenic drift and antigenic shift rates of AIVs. In this study, no viral shedding was detected via trachea or cloaca and no significant pathological lesions were detected in lungs and antibody titers were measurable for all the vaccinated groups i.e., 100HA, 200HA and 400HA. Such a high-level protection is always desirable for a potential vaccine development especially while considering the gene-donor capability of H9N2 AIV from zoonosis perspective. These findings align with Jin’s findings who also reported 100% protection as a result of formalin based inactivated vaccine against H5N8 [40]. Jin et al. [40] also used the similar protocols for inactivation as used in this study. Bortolami et al. [21] also achieved protective HI titers (∼12 log2) using 128HA units of H9N2 (A/Chicken/Saudi Arabia/3622-31/13) AIV in formalin-inactivated (0.1%) oil emulsion vaccine which align with our findings. The same adjuvant to antigen ratio was used and no tracheal shedding was detected in the birds challenged with 10^3^ and 10^4^ EID_50_/100μl with exception of 10^6^ EID_50_/100μl. In our study, there was no detection with 10^6^ EID_50_/ml and reason may be underlying virulence of different isolates. Additionally, though histopathology revealed efficiency of prepared vaccine yet immunohistochemistry was not performed to investigate the presence or absence of antigen in lung tissues. Hence, it is also a limitation in the assessment of this vaccine.

Although there was no statistically significant difference in titers of all vaccinated groups, it is interesting to note that average mean titers of each vaccinated groups remained higher than the minimum threshold required for full protection. WOAH [16] recommends a threshold of 1:128 for full protection and in this study, the lowest evaluated GMTs i.e., 1:269 (2^8.32^) by 100HA group remained above 1:128 on 30^th^ day post vaccination. This finding supports the observed protection after H9N2 (A/Chicken/Korea/S1/2024) AIV challenge in vaccinated birds. Here, it is also important to mention that we overall performed HAI with a protocol which tends to give titers about one dilution lower. i.e., using 8HA viral units rather than using 4HA units as recommended by WOAH [16].

Antigen content is a critical component of an effective vaccine, especially in case of AIVs, decreased HA content or titers brings about the decreased antigenicity [18]. Though 200HA antigen group showed the maximum titers, 100HA units may be sufficient to induce protective titers in chickens in 30 days against H9N2 (A/Chicken/Korea/S1/2024) AIV. However, the field-based trials on larger number of birds are recommended to actually ensure it. Kilany et al. [38] reported that vaccination with H9N2 (A/Ck/EG/114940v/NLQP/11) AIV protected viral shedding using 250 and 300 HA units which is consistent with this study. However, there was statistically significant difference in antibody titers within groups (< 250HAU, and >300HAU) on second and fourth week post vaccination in SPF chickens which contradicts with our findings. Overall, antibodies titers were higher in Kilany’s study. However, any specific reason remains unknown and may be attributed to virulence or antigen strength of the different isolates because isolates in both studies belong to different lineages i.e., G1 like lineage and likely Y280 lineage. Also, Kilany’s study did not mention the HA units used in HAI. Interestingly, though the antibody titers were higher overall, there was no statistically significant difference in HAI titers in commercial broilers which is in a way consistent with our finding if we don’t take difference of SPF and commercial chickens into account. Another interesting difference is rising HAI titers with increasing HA units in vaccination dose noted by Kilany et al. [38] but in our study 400HA groups showed decline in HAI titers from day 20 to day 30 and we consider it because of limited sample size and it may be taken as limitation of this study.

Regarding virus inactivation, usually 0.1% of formalin is recommended by WOAH [16] but Choi et al. [18] observed decrease in H9N2 viral titers after treating with 0.1% formalin at 37 and shifting to 20 improved the inactivation results. Park et al. [24] observed cloacal and oropharyngeal shedding after using 0.2% formalin-based inactivated H9N2 at 22 . Kilany et al. [38] also used 0.2% formalin for inactivation. In this study, virus was immediately kept at 4 after treating with 0.02% formalin and there was no decrease in titers post-inactivation and no viral shedding was detected. However, Jin et al. [40] also remained successful in inactivating the H5N8 AIV without alteration in antigenicity using 0.01% formalin at 4 for 24 hours. Park et al. [36] used 0.1% formalin at 20 for 18 hours for inactivation of H9N2 AIV and verified inactivation. Hence, not only formalin percentage but also optimum temperature, and mixing protocol seem critical to achieve reasonable inactivation without losing viral antigenicity. Formalin is reported to cause alkylation of amino and sulphydrilic groups in influenza virus which knocks out infectivity while maintaining the antigenicity [45]. If exposed to high concentration and non-standardized protocol, it may cause damage to protein structures leading to loss of actual viral symmetry and loss of antigenicity [46]. Viral titers, strain specific virulence or antigenicity and pathogenicity, and EIDs may also play critical role in inactivation protocols as previous studies differed in these factors with this study [18, 24, 40] but these factor remain underaddressed [46]. Previous literature also shows that formalin-based inactivation protocol is dependent on different strains and different isolates of AIVs [46, 47]. Based on our observation and experience, we consider the purification of allantoic fluid i.e., either directly allantoic fluid was inactivated or it was purified before inactivation, is an also important vaccine formulation factor. Though exact formulations of vaccines are commercial secrets, a systemic or meta-analytical study grouping strains or isolates by lineages may reveal significant findings in optimizing protocols for H9N2 AIV isolates inactivation. Further, comparative studies utilizing modern adjuvants may also improve such inactivated vaccines. Another important limitation of this study is lack of assessment of purity and sterility of bulk material though all the procedures including virus handling, propagation, vaccine formulation and final bulk volume preparation were carried out in a BSL-2 facility under strict biosafety and biosecurity protocols.

Usually, mild cellular flow is normal in avian lungs which is due to type-I and type-II respiratory cells in avian lungs [48]. However, in this study, we suspect a bit more cellular infiltration in 100HA group as compared to control group which is probably due to immune response to viral challenge. This immune response was strong enough to inhibit viral replication and shedding as evidenced by protection data. For 200HA group, there was a minor suspect of mild cellular infiltration during microscopy but it was comparable to normal infiltration in control group and hence, it was not differentiated further.

Usually, inactivated vaccines are sufficient to provide immunity for more than a month with a single dose rather than multiple doses as seen in the previous studies [15, 18, 40]. Findings in this study also support this phenomenon. This approach can be useful to protect broiler flocks but one should take care of influence of maternally induced antibodies and shorter life span of the meat producing breeds [49]. But there are evidences of intensive vaccination programs against AIV based on multiple doses in layer, breeder and grandparent flocks [38]. Based on this comparison, is double dose required for long term protection in layer and breeder flocks? Can it stop production losses in laying flocks? These are the questions left unanswered and may be explored in further studies for long duration flocks. Single dose seems a suitable option for broiler production systems. However, Shin et al. [37] compared laying hens vaccinated once and twice using inactivated vaccine against H9N2 (A/Chicken/ Korea/ADL0401) AIV. Interestingly, no significant differences were observed in any of the studied parameters including feed consumption, egg production, protection, HAI titers and egg yolk color. Obviously, there may be difference in virulence of diverse and emerging isolates. As this is first trial for this specific isolate i.e., (A/Chicken/Korea/S1/2024), independent studies should be preferred for age specific, breed specific and different kinds of flocks rather than relying on the findings from previous isolates.

While considering H9 AIV context, it’s most likely to focus on H9N2 and in fact, about 75% isolates of H9 match with N2 and give H9N2 [9]. In South Korean context, reporting of H9N8 in 2006 and H9N2 heterologous isolates in the time window of 2001 to 2020 creates a significant point to ponder about overall protection against H9 isolates in poultry. Usually, multiple doses are seen to induce not only heterologous protection [36, 50] but also cross protection [28, 40, 51]. Can the multiple exposure approach by this vaccine serve as a protective umbrella in poultry against heterologous H9 isolates? Such a study meant for evaluating heterologous protection may be a wise direction in real-time scenario of South Korean poultry dynamics.

Changing the seed strain for vaccine in poultry is not just important for veterinary sector, it’s also about human prevention and protection from zoonosis. Madan et al. [52] and Stephenson et al. [53] have already evaluated inactivated vaccines in human adults in phase I/II and phase I trials against (A/chicken/Hong Kong/G9/1997 NIBRG-91) and (A/Hong Kong/1073/99) H9N2 AIV, respectively. Hence, considering the seropositive rate of H9N2, this study can be significantly extended to human vaccinology, especially in South Korean context where there is no phase I or II trial of inactivated vaccines against H9N2 to the best of our knowledge. This study focuses on humoral immunity rather than cellular immunity which is a limitation. Patterns of cellular immunity against this inactivated vaccine may be studied in poultry and extended to human immunology as avian immunology has provided base to a considerable phenomenon of human immunity [54].

## 5. Conclusion

Since H9N2 is a serious veterinary as well as zoonotic issue, update of vaccine seed is necessary for efficient control and regional eradication of this infection. This study shows that a formalin-inactivated oil-emulsion vaccine based on the recent Korean H9N2 isolate (A/Chicken/Korea/S1/2024) is immunogenic and protective in SPF chickens. Current findings suggest that antigen content can be reduced without losing protection, which would lower production costs and allow more doses per batch. These findings support H9N2 (A/Chicken/Korea/S1/2024) AIV as a candidate seed strain. Larger field studies are needed to for more reliable results, to confirm the optimal dose and to assess cross-protection against heterologous H9 viruses, duration of immunity, and performance in commercial chickens with maternal antibodies.

## Author Contributions

SHS conceived and designed the experiments. AR and HS performed the experiments. All authors contributed to writing the manuscript and approved the manuscript.

## Data Availability

Data and materials are available from the corresponding author on reasonable request.

